# The benefits of bacterial pan-immunity depend on phage diversity and defence specificity

**DOI:** 10.64898/2026.12.03.771134

**Authors:** Taoran Fu, Claudia Igler, Anna Olina, Aleksei Agapov, Christian D Harrison, Matthew JN Thomas, Rosanna CT Wright, Multi-Defence Consortium, Stineke van Houte, Katharine Z Coyte, Edze R Westra, James PJ Hall, Michael A Brockhurst

## Abstract

Bacteria have evolved many functionally diverse anti-phage defence systems that are variably distributed among genomes. The pan-immunity hypothesis predicts that such distributed immunity provides population-level protection against attack by diverse phage communities, however this remains untested experimentally. Here, using experimental populations combining engineered bacterial strains encoding single defence systems, we show that the fitness benefits of distributed immunity required phage diversity. Specifically, against the diverse phage community, but not against single phage, we observed that defence richness and synergy between specific pairs of defences increased bacterial population protection. Fitting our experimental data to a mathematical model showed that including emergent defence-defence interactions significantly improved model explanatory power, suggesting that the benefits of defence diversity could not be predicted from the pairwise defence-phage interactions alone. Finally, we extended the model to test how bacteria-phage infection network structure shapes the benefits of distributed immunity. Modularity of the defence-phage network arising from defence specificity increased the benefits of distributed immunity by enhancing the positive effect of defence richness on bacterial population protection, an effect that strengthens with phage diversity. Together, we provide strong empirical and theoretical support for the pan-immunity hypothesis by identifying the conditions under which distributed immunity is beneficial, alongside generalisable ecological mechanisms explaining why defence diversity and phage diversity are positively correlated in natural microbiomes.

## Introduction

Bacteria have evolved multiple functionally diverse defence systems to protect against phage infection, and over 100 types of defence systems have been identified so far^1–3^. Broadly, these comprise defence systems that destroy the infecting phage directly versus those that interfere with phage infection indirectly by inducing dormancy or death of phage-infected cells^1,4,5^. The distribution of defence systems is highly variable among genomes, such that even within a species, both the number and content of defence systems per genome can vary widely^5–8^. Although some individual strains encode many defence systems, repeated observations across multiple bacterial species show that most strains encode a moderate number of defence systems, with an average of 5-9 defence systems per bacterial genome^5,9^.

The pan-immunity hypothesis proposes a mechanism by which such between-genome variation arises: strains gain new defence systems by horizontal gene transfer and lose defence systems due to fitness costs, such that a diversity of strains encoding different defence systems persists at the population level, providing a breadth of immunity whilst minimising the fitness burden to each individual strain. Less clear is whether, and under which conditions, such diverse distributed immunity would be beneficial.

The biodiversity-ecosystem functioning (BEF) framework^9–12^ provides a way to quantify the benefits of diversity and identify the causes of those benefits. Although usually applied to ecological communities^5,13–17^, BEF approaches can also be applied to populations containing diverse genotypes^19,20^. Here, genotype richness can be experimentally manipulated and population-level functions, such as growth, then measured. Variation in growth across diversity levels can be partitioned into the contribution of genotype richness (both linear and non-linear effects) and the contribution of genotype identity and interactions between different genotypes^11,21^.

For populations of genotypes varying in defence systems, a positive genotype richness effect would represent the adaptive benefit of distributed immunity, likely to be explained by positive interactions between different genotypes, whereas genotype identity effects would represent the individual contributions of specific defence systems^21–25^. Here, we use the BEF framework to understand the causal drivers of benefits of distributed immunity.

Considering distributed immunity within the BEF framework leads to simple ecological predictions about the conditions where adaptive benefits of distributed immunity are likely to emerge. First, benefits of diversity are more likely where multiple ecological niches increase the ecological opportunity for niche partitioning between genotypes^27–32^. In the context of phage-defence interactions, niches are equivalent to phages and thus positive defence richness effects are more likely against diverse communities of multiple phages than against single phage. Second, benefits of diversity are stronger for specialists occupying different ecological niches, allowing higher complementarity, than for generalists occupying overlapping niches^33^. As such, stronger defence richness effects are expected where different defence systems show specificity and target different phages, leading to a more modular bacteria-phage infection network^34^ (BPIN). Together, we therefore predict that adaptive fitness benefits of distributed immunity are most likely to emerge against diverse phage communities where the individual defence genotypes show specificity and minimal overlap between the sets of phages targeted per defence genotype.

In this study, we combined BEF experiments and mathematical modelling to understand how phage diversity and defence specificity affect the benefits of distributed immunity. For the BEF experiments we used an engineered strain of *Pseudomonas aeruginosa* PAO1 (dPAO1^35^) from which defence systems and genomic mobile elements have been removed and into which we introduced a plasmid carrying one of six functionally diverse defence systems. Using this panel of strains, we assembled populations of varying defence richness comprising all possible combinations of 1, 2, 4, or 6 defences per population. Population growth was quantified in the presence or absence of either a 3-phage community or each of these phages individually. Benefits of distributed immunity were only observed in the presence of the 3-phage community. Next, we built a mathematical model of this system, which showed that emergent positive interactions between defence systems contributed to the benefits of distributed immunity. Finally, we generalised this model to show that benefits of distributed immunity are stronger for more modular (i.e., higher specificity) defence-phage interaction networks.

## Results

### Defence systems vary in specificity and overlap of protection

To build an experimental system representing naturally-occurring defence diversity in *P. aeruginosa*, we first used DefenceFinder^5^ to quantify the distribution of defence-system subtypes across RefSeq *P. aeruginosa* genomes. We then selected six defence systems that occurred at intermediate frequencies and represented distinct mechanistic classes: nucleic acids degradation, MANTIS/GaoRL^36,37^ and Shedu^38,39^; signalling-mediated abortive infection, Pycsar^37,40^ and CBASS^37,41^; and non-signalling defences including Shango^42^ and abortive infection system, AbiD^43^ (Fig. 1A). These systems were cloned into plasmid pLoLa^37^ under the control of their native promoter and introduced individually into dPAO1, a derivative strain of PAO1 from which all known defences and prophages have been removed^35^ (Fig. S1).

**Figure 1.**
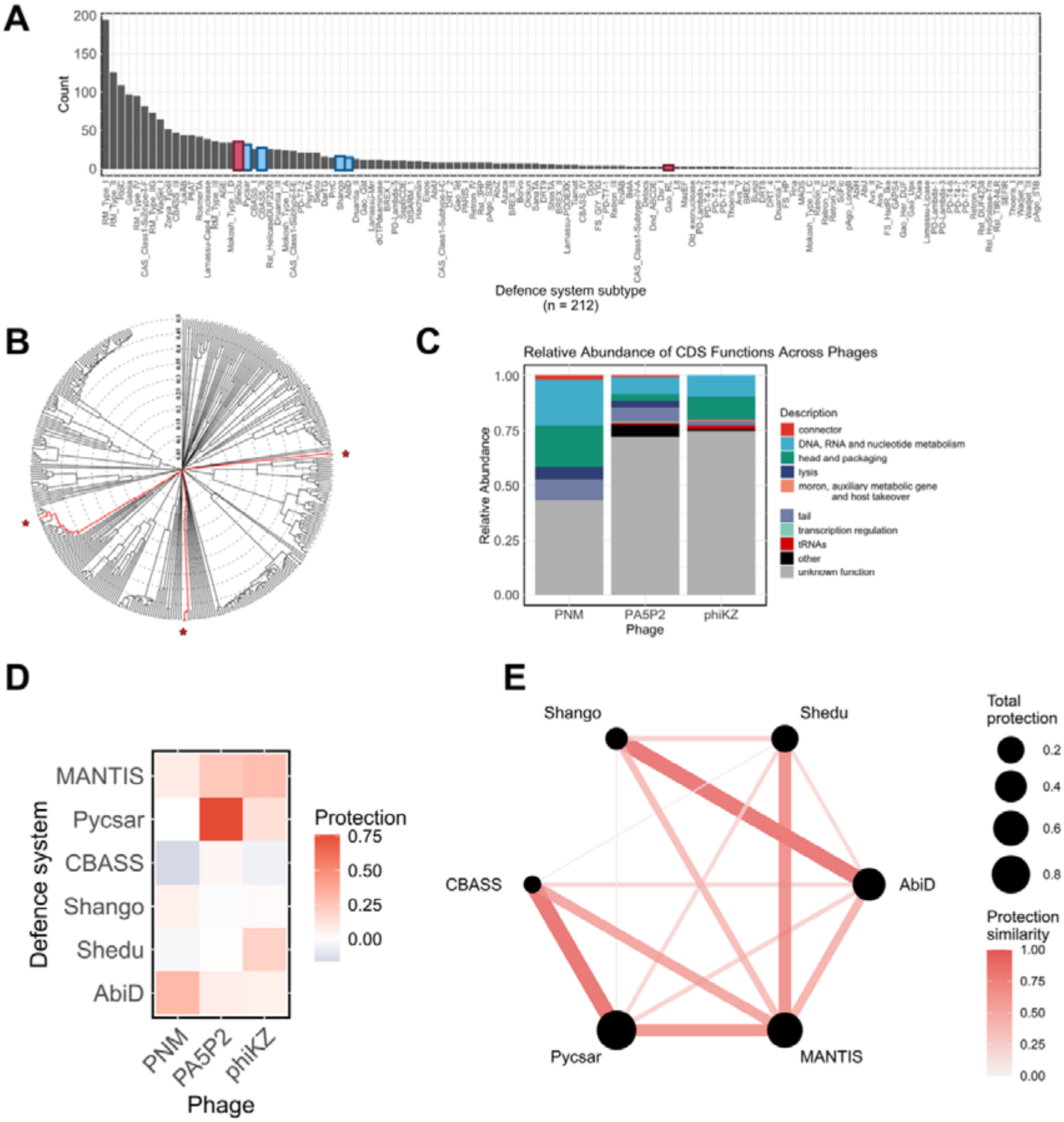
An experimental system with six diverse bacterial defence systems and three distinct phages. (A) The frequencies of the defence systems are intermediate among all reported defence systems across all Refseq *Pseudomonas aeruginosa* strains on Defensefinder^5^ (*n* = 212). The two distinct defence outcomes were plotted in blue (abortive infection, Abi) or red (non-Abi); (B) Three diverse bacteriophage, PNM, PA5P2, and PhiKZ are shown across a proteomic tree of *P. aeruginosa* phages (*n* = 357). (C) Functional annotations of the three distinct phages, normalised by the size of their genome. (D) Bacterial defence protection profiles against each phage. Protection was quantified as bacterial growth (AUC) improved by each defence, relative to the mCherry plasmid control. (E) Cosine similarity of defence protection profiles across three phages, with edge width and colour indicating similarity and node size indicating total protection (see Methods).

To quantify the defence specificity of each defence system we challenged these strains with three genetically and functionally diverse *P. aeruginosa* phages, PNM^44^, PA5P2^45^ and phiKZ^45^ (Table S4). These phages are well separated across a proteomic tree of *P. aeruginosa* phages and differed in genome size and genome content (Fig. 1B-C) but all infect via the same cell-surface receptor: the type-IV pilus. Defences varied in their specificity and breadth of phage protection (Fig. 1D). MANTIS^37^ conferred broad protection across the three phages, whereas Pycsar provided particularly strong protection against PA5P2, demonstrating higher specificity. Among the other defences, CBASS and Pycsar showed highest overlap of protection ranges, while CBASS and Shango showed the least overlapping phage protection (Fig. 1E). Our experimental system thus included defence systems that varied in phage specificity both in terms of the breadth and identity of protection.

### Distributed immunity is beneficial under multi-phage challenge

Bacterial populations were assembled at identical total starting density but with differing defence richness, containing one, two, four or all six defence systems in all possible combinations. These populations were then challenged either with a single phage or with the three-phage community at a multiplicity of infection (MOI) of 1, and bacterial population performance was quantified as the area under the OD600 growth curve over 24 h. Bacterial population growth increased with defence diversity against the diverse 3-phage community, but not against single phages (Fig. 2A, at 24 h, GLMM, Wald χ²1 = 8.55, *p* = 0.0035; estimated slope = 0.2255, slope varied by single vs phage cocktail: 5,000 permutation tests, p = 0.014). Against the 3-phage community, the positive relationship between defence diversity and growth progressively strengthened over the experiment (Fig. 2B, GLMM, defence richness × time × phage treatment interaction, Wald χ²69 = 284.97, *p* < 0.0001). Thus, benefits of defence richness were conditional on phage diversity.

**Figure 2.**
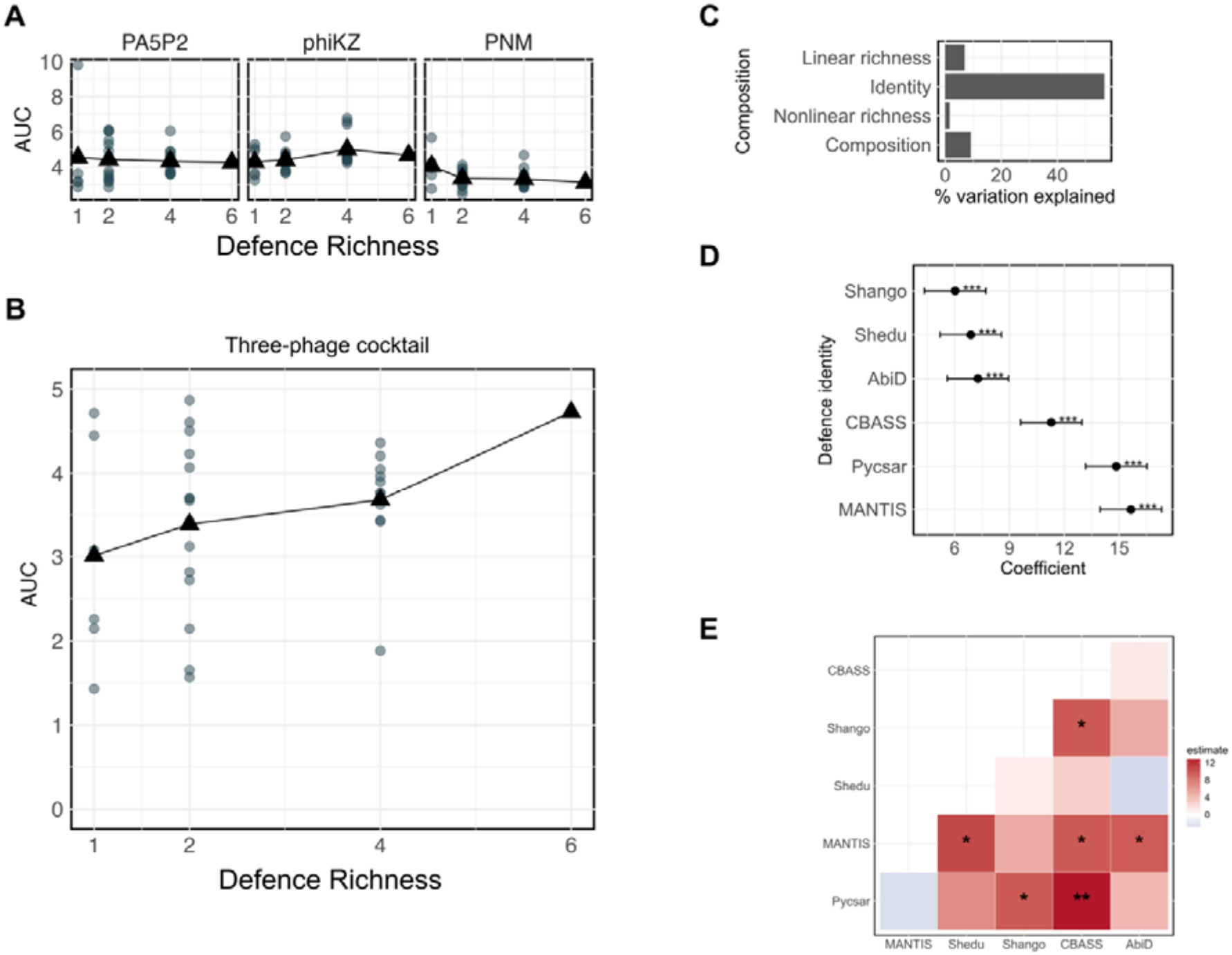
Defence richness effect and its decomposition. (A-B) Bacterial population performance was quantified as the area under the 24-h OD600 growth curve (AUC) (A) under single phage treatment PNM, PA5P2, and phiKZ (as labelled), shown as labelled in subpanels; (B) under three-phage cocktail. Each point represents the AUC of an independently assembled bacterial population, with three experimental replicates tested for each community. Triangles indicate the mean AUC at each defence richness level and are connected by lines to show changes in mean population performance with increasing defence richness. (C) Percent (%) of total sum of squared explained by each decomposition of the richness benefit. (D) Estimated coefficient of each defence under phage cocktail and (E) pairwise interaction estimated from the Diversity-Interaction model.

To further examine the causes of the positive effect of defence diversity against the 3-phage community, we partitioned the effects of defence diversity using the linear modelling framework of Bell et al^11,21^. Consistent with an adaptive benefit of distributed immunity, we observed a significant monotonic defence richness effect on bacterial population growth (Fig. 2C, linear richness effect: Sum of squares (*SS*) = 73.219, 6.90 % of total *SS*, *F_1,107_* = 7.9311, *p* = 0.0058; non-linear richness effect: all *p* > 0.05, Table S1). However, alongside this we also observed significant effects of defence identity (Fig. 2D, Table S2, *SS* = 602.55, 56.8 % of total *SS*), with MANTIS being the strongest individual defence. Finally, interactions between defence systems contributed to variation in growth between defence combinations within diversity levels (defence composition SS = 97.209, 9.16 % of total SS).

To better understand the contribution of interactions between defence systems to population growth against the 3-phage community we next performed Diversity-Interactions (DI) analysis^12,46^. The strength of interactions varied among defence-defence pairs but were significantly positive for 6 defence pairings (Fig. 2D and E, Table S3). CBASS and Pycsar showed the most positive defence-defence interaction, with CBASS and MANTIS having positive pairwise interactions with 3 defence systems each, and Pycsar with 2 defence systems. Defence interactions were weaker against single phage challenge and not observed at all in the absence of phage (Fig S2). Interestingly, we observed no correlation between defence specificity overlap (Fig 1E) and defence pair interaction strengths against the 3-phage community (Fig 2E; Fig S3; ANOVA, *F_1,13_* = 0.6473, *p* = 0.4356), suggesting that positive defence-defence interactions do not simply reflect nonoverlapping protection ranges.

Taken together, these data suggest that benefits of distributed immunity arose from an overall positive defence richness effect and synergy between specific pairs of defence systems.

### Emergent defence-defence interactions mediate the benefits of distributed immunity

We next asked whether the experimentally observed benefits of distributed immunity could be predicted from the defence-phage interaction network alone, or if knowledge of the emergent defence-defence interactions is also required. We first parameterised a bacteria-phage infection model using bacterial population growth quantified under single-phage attack (Fig. 3Ai, and Fig S4). Protective effect strength of each defence system per phage were parameterised using the defence-phage infection network (Fig 1D, S4, and Supplementary note 4), and demographic consequences of defence were modelled differently for nucleic acid-degrading-type versus dormancy-type defence functional groups (see Supplementary Note 1 and 2). The former assumed cell recovery following successful defence, whereas the latter resulted in cell death despite successful prevention of phage propagation. In the base model, defence systems did not interact beyond inherent self-limiting competition, whereas in the interaction model we incorporated defence-defence interactions scaled according to the experimentally observed pairwise interaction matrix (Fig 2E, Supplementary Note 2). Bacterial population growth, with or without defence interactions, was simulated and quantified as an AUC allowing direct comparison between experimental and simulated populations.

**Figure 3.**
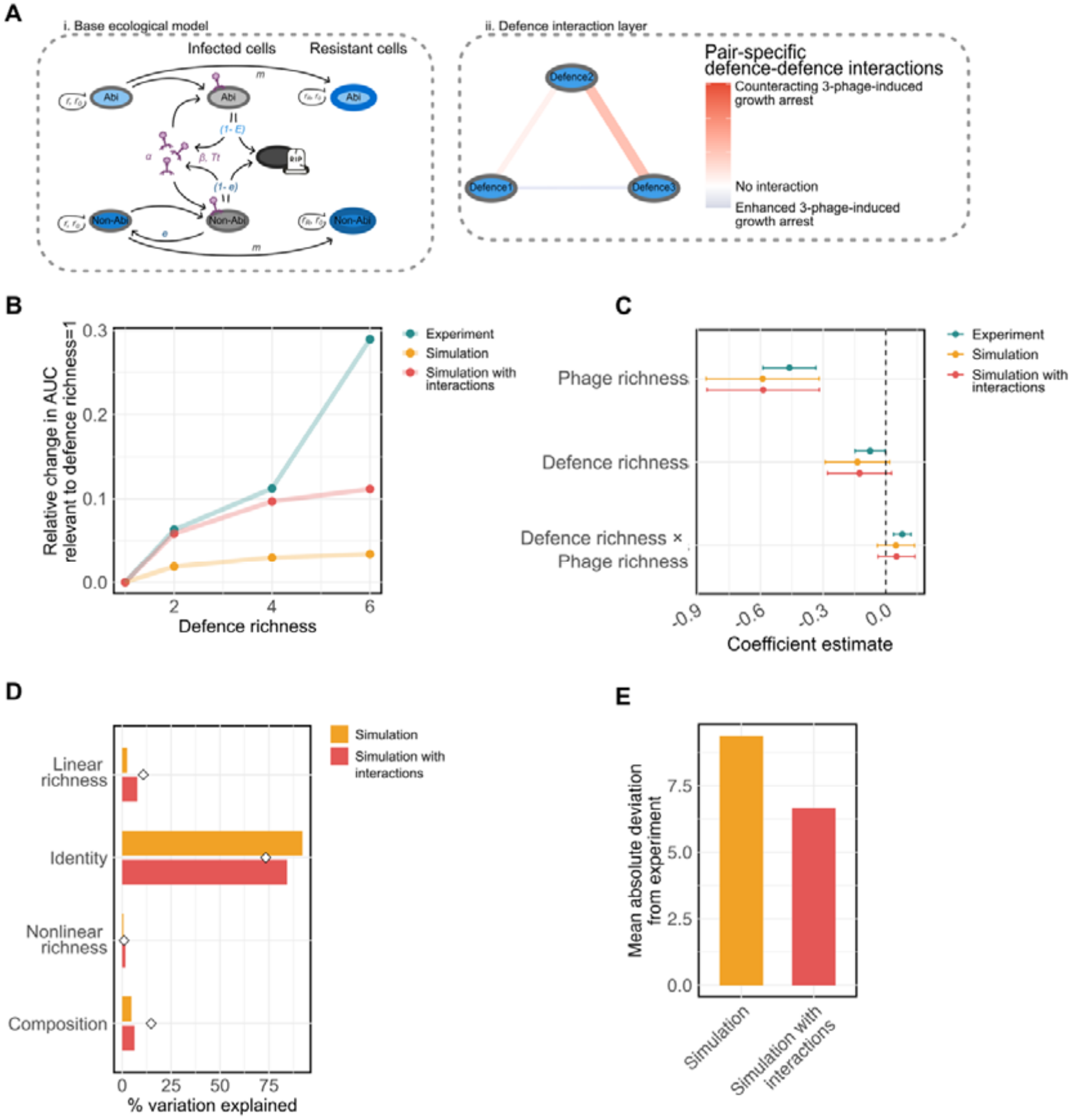
Simulations recapitulate the phage-diversity-dependent richness effect, while incorporating defence pair-specific interactions improves correspondence with the experimental Bell decomposition. (A) Mathematical schematic showing (i) the base ecological model and (ii) defence pair-specific modulation of interactions. Positive pair-specific interactions were implemented as reduced inhibition, whereas negative interactions increased inhibition. (B) Relative average change in AUC, normalized to defence richness = 1, with increasing defence richness in the experiment and simulations. (C) Comparison of estimated coefficients for the defence richness, phage richness, and their interaction in the experiment and simulations. Points show coefficient estimates and error bars indicate ± SE. (D) Bell decompositions under three-phage cocktail for the experiment and simulations without or with defence pair-specific interactions. Experimental values are shown as reference markers (diamond dots), while bars show simulated decompositions. Incorporating defence pair-specific interactions increased correspondence with the experimental contributions of linear richness, identity, and composition. (E) Mean absolute deviation of the simulated decomposition of the richness benefit from the experimental decomposition across the four components, based on percentage of variation explained.

As in our experiments, benefits of defence diversity were only observed against a diverse phage community (Fig 3B, 3C and S5). Including the pairwise matrix of defence-defence interactions consistently improved the fit of the model to experimental data, both in terms of the overall population growth across defence diversity (40.8% reduction in the summed difference, Fig 3B) and the estimates of defence richness, identity and composition effects (reduced mean absolute deviation from 9.37% to 6.66 %; Fig 3D and 3E). As such, emergent interactions between defence pairs appear to play an important role in determining population-level protection against a diverse phage community.

### Benefits of distributed immunity increase with defence-phage network modularity

Our experimental system has a fixed defence-phage interaction structure containing both specialist and generalist defences against 3 phages; however, our model allows exploration of a wider range of defence-phage interaction network structures.

Specifically, we wanted to test our prediction that higher defence system specificity, and thus stronger network modularity, would lead to greater benefits of distributed immunity. As such, we expanded the base model (Fig. 3Ai) to simulate defence-phage networks of 100 defences against up to 6 phages. Within each level of phage diversity, we generated different defence-phage network structures that varied in the degree of modularity whilst maintaining equal overall connectance (Fig. 4A) and simulated the effect of manipulating defence diversity on population growth.

**Figure 4.**
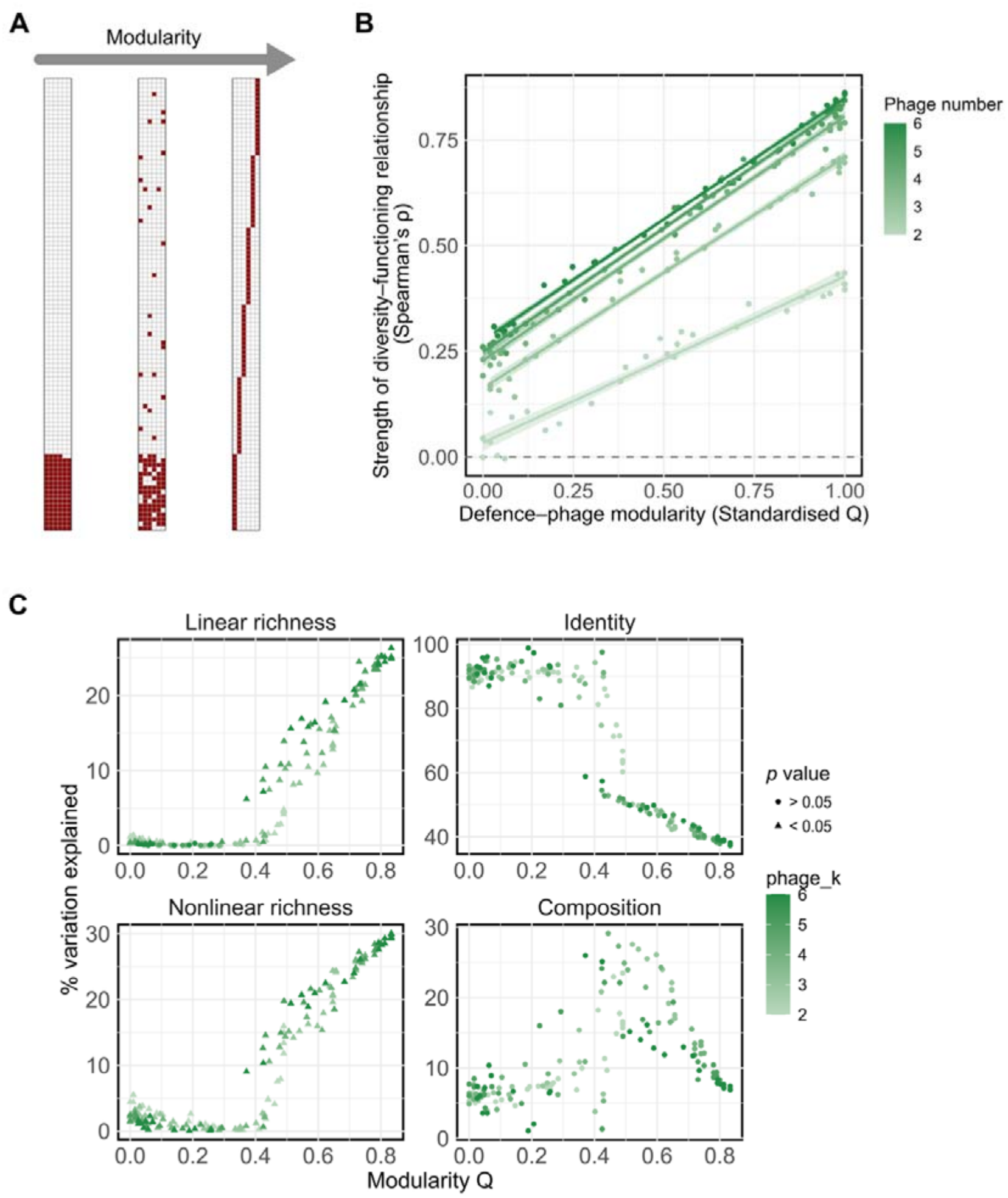
Network modularity determines the strength and structure of diversity-driven collective protection. (A) Examples of simulated defence-phage interaction matrices across a gradient of modularity. Red cells indicate protective defences against the phage. (B) The strength of the defence diversity-growth relationship increased with defence-phage network modularity and phage richness. Points represent individual defence-phage interaction matrices, colours indicate phage richness, and lines show fitted linear relationships. (C) Bell decomposition of simulated communities showing how the percentage of total variation explained by linear richness, defence identity, nonlinear richness and composition shifted across the modularity gradient. Identity dominated at low modularity, whereas estimated richness- and composition-dependent components increased as modularity increased. Points represent individual interaction matrices, colours indicate phage richness (phage_k), and point shapes indicate whether the estimate is significant (circle, *p* > 0.05, triangle, *p* < 0.05).

Consistent with our hypothesis, the strength of the positive relationship between defence diversity and population growth increased with network modularity and more so at higher phage diversity (Fig. 4B; LM, phage richness: *F_1,156_* = 499.005, *p* < 0.0001; standardised modularity: *F_1,156_* = 1718.120, *p* < 0.0001; phage richness × modularity interaction: *F_1,156_* = 14.629, *p* = 0.0002). To better understand the underlying causes of these patterns we partitioned the contributions of defence richness (both linear and nonlinear effects), defence identity and defence composition (Fig. 4C). The relative contributions of linear and nonlinear defence richness increased with network modularity (quasibinomial models of the proportional variance, linear: χ²□ = 1096.98, *p* < 0.0001; non-linear: χ² = 757.29, *p* < 0.0001), whereas the relative contribution of defence identity declined (χ² = 972.86, *p* < 0.0001), confirming stronger benefits of distributed immunity emerge when diverse defences are more specialised with less overlapping protective ranges. Interestingly, the relative contribution of defence composition peaked at intermediate network modularity (Davies test, *p* < 0.0001; quasibinomial model breakpoint = 0.5811, *CI* = [0.5478, 0.6145]). This suggests that where diverse defences have partially overlapping protective ranges it matters more which specific defences are present.

## Discussion

The pan-immunity hypothesis provides an explanation for how diversity in defence system content emerges among bacterial genomes, creating distributed immunity across populations. Less clear is under what conditions such distributed immunity is beneficial. Here, using BEF experiments and mathematical modelling we identify two key drivers of benefits of distributed immunity: phage diversity and defence specificity. Both are likely to be commonly realised in natural communities and may explain the predominance of intermediate defence system number per genome seen in many species alongside widespread positive correlations between defence diversity and phage diversity observed in metagenomes^47–50^.

Using the BEF framework we revealed simple ecological mechanisms explaining the benefits of distributed immunity: Phage diversity creates greater ecological opportunity for different defence systems to contribute to collective protection, whereas defence-phage network modularity increases the chance that an additional defence genotype will expand the breadth of collective protection. However, alongside these simple niche-based mechanisms, we observed emergent synergies between specific pairs of defence systems that are not explained by their protective “niches” alone. Previous studies have reported synergy between different defence systems coresident within cells^22,51,52^, whereas here defence-defence synergies are occurring at the population level. It is likely that several eco-evolutionary mechanisms may contribute to this population-level defence-defence synergy, including suppression of phage amplification, herd immunity^53^, and reduced probability that phages can escape multiple defence systems simultaneously. Future work directly comparing defence-defence interactions at population- versus cellular-levels is needed to distinguish ecological from molecular mechanistic drivers of synergy.

Distributed immunity is a population-level phenotype. Our work shows that distributed immunity provides a benefit to a population, but for distributed immunity to qualify as a genuine population-level ‘adaptation’ — that is, an outcome of natural selection^54^ — it must have evolved *because* of the benefit it now provides. Such a criterion is challenging to meet for distributed immunity: unlike population-level adaptations like antigenic variation, defence system diversity is not produced by a specific genomically-encoded diversity-generating system^55^, and so the benefits of diversity do not fall on a single bacterial genotype. Mixing and migration, common occurrences for a ubiquitous environmental organism like *Pseudomonas aeruginosa*, means that between-population group selection is likely to be relatively weak, and consequently defence diversity is likely maintained through processes other than strict group selection between populations. Negative frequency-dependent selection for rarer defences or defence combinations could promote population-level diversity, which in turn provide population-level protection. Defences are frequently encoded by and transferred on mobile genetic elements, gain (and loss) of which inherently generates defence complement diversity across a population which improves mobile element fitness by sustaining a pool of potential recipients^56^. Our results can also be framed in the context of multi-defence systems encoded within a single genome, which may mitigate their fitness costs by heterogenous expression at a population level; here population-level protection would be produced by a specific diversity-generating system. While our data demonstrates that population-level defence diversity is beneficial to a population, the evolutionary and ecological processes responsible for generating the diversity warrant further exploration.

In our general model the adaptive benefit of distributed immunity was higher for more modular defence-phage interaction networks. Previous meta-analysis has reported that in natural systems bacteria-phage infection networks were more frequently nested than modular within individual studies, while larger scale BPINs sampled from geographically separated sites, have been shown to be highly modular^34,57^. Together, this suggests that pan-immunity may be most strongly selected for at larger between-population geographic scales. Importantly, nestedness and modularity are ends of a continuum and a BPIN can have both structural properties at once. Indeed, our experimental system defence-phage network had an appreciable modularity value of 0.46 despite a high nestedness value of 0.72; consistent with this mixed-BPIN structure we observed both a significant linear richness effect and a significant identity effect. Our model suggests that both the linear and nonlinear defence richness effects increase rapidly above an intermediate threshold level of modularity (Fig. 4C). As such, benefits of distributed immunity are likely to accrue at within-population geographic scales even for partially modular mixed BPINs.

It is probable that mechanistic differences between individual defence systems will alter their degree of specificity, and hence defence-phage network structure.

Whereas nucleic acid-degrading-type defences based on general phage DNA features are likely generalists, dormancy-type defences are believed to be more efficient against phages whose replication relies strongly on host metabolism and rapid lytic cycles^58–60^. Specificity may also depend upon coevolutionary history, whereby the protective range of a system may narrow over time as phages acquire adaptations to evade that defence system. As such, recently acquired or rare defence systems may be more likely to show broad protection than ancient or common systems. Although not considered here, CRISPR-Cas systems are known to rapidly generate distributed immune diversity through spacer diversification at the population-level during coevolution with phages^61–63^. This adaptive immune process is broadly equivalent to the effects of distributed innate immune system diversity we show here, broadening the relevance of distributed immunity for bacteria-phage interactions.

There are a range of potential broader implications of our results. These findings could inform the design of synthetic populations or communities used in biotechnology where phage infections cause collapse of bioreactors^64–66^. Our data suggest that distributing defence systems across cells could create highly resilient populations that are robust to phage infection, whilst minimising the per capita cost of defence. More broadly, our results help to explain why distributed immunity is favoured in other nonbacterial systems. For example, in humans, animals and plants, population-level immune diversity have been shown to slow the progress of epidemics^67–71^. Therefore, our study provides empirical and theoretical support for the pan-immunity hypothesis and contributes to the growing body of work on distributed immunity.

## Methods

### Bacterial strains, bacteriophages and culturing conditions

Defenceless *P. aeruginosa* strain was derived from the laboratory strain MPAO1^72–74^, with known defence systems deleted (named dPAO1^35^). The six defence systems used in this study were derived from *Pseudomonas aeruginosa* strains (see Supplementary Excel spreadsheet S1). Shedu and Shango were amplified by PCR from P. aeruginosa PA14 genomic DNA. CBASS was derived from strain E10, Pycsar from strain Paerg001, MANTIS from strain AZPAE1502, and AbiD from strain XMG; for these four systems, the corresponding defence loci were synthesised as gBlocks. The resulting defence-system constructs were cloned into the pLOLA plasmid^75^ and introduced individually into the defenceless *P. aeruginosa* dPAO1 background (Fig. S1), with a gentamycin marker gene. Overnights of bacterial strain carrying the plasmid-encoded defences were grown in King’s B medium (KB)^76^ supplemented with the selective antibiotic, 50 µg /mL gentamycin, to maintain the plasmid, at 37°C with 180 rpm.

Glycerol stocks of bacteriophages (Table S4) were streaked on KB 1.5% agar plates with a fresh bacteria lawn of dPAO1 inoculated at 1%, and incubated at 37°C overnight. Phages were then picked from single plaques and amplified using the defenceless background dPAO1 in the same growing condition as described above. Overnights were then filtered using 0.22 µm PES filters with syringe and the filtrates were collected and stored at 4°C for up to two weeks. Filtrates were then serial diluted in fresh KB medium and spotted on 1.5% agar plates with a soft lawn (KB supplemented with 0.6% agar) of dPAO1 inoculated at 1% to quantify the phage titter PFU/ml. The filtrates and PFU concentrations were checked the day before the experiments.

### Infection assay, assembled communities and bacterial population performance assay

All bacterial growth in liquid broth was measured following 1% inoculation of fresh bacteria overnights into a final volume of 200µL KB medium supplemented with 50 µg/mL gentamycin. Bacterial populations with varying defence richness were assembled from bacterial overnights at a final volume of 200 µL, into a 96-well plate using Opentrons OT-2 liquid handling robot (Opentrons Labworks, Inc., New York, NY, USA) and Opentrons P300, with a random layout generated beforehand by an R script. Bacteria and phages were then diluted and inoculated into fresh KB supplemented with gentamycin at a final dilution of 100 times and a final volume of 200µL. Phage infections were set up at a total MOI of 1, with phage titres and bacterial densities determined beforehand by spot assay and plating, respectively. A breathable membrane (Breathe-Easy® sealing membrane, Sigma-Aldrich, St. Louis, MO, USA) was sticked onto the plate with a roller to allow oxygen exchange and prevent cross-contamination between wells. Absorbance at 600nm (OD600), at 37°C with 800rpm, were taken every 20 minutes over 24 hours, in a plate reader (BioTek LogPhase 600 Microbiology Reader, Agilent Technologies, Santa Clara, CA, USA).

For each run, a phage-free and all different phage treatments were measured using the same plate reader. The bacterial performance under each treatment was measured in three individual runs.

AUC were then calculated from bacterial growth curves using R package “flux”. Relative growth of a defence system against a phage was quantified as

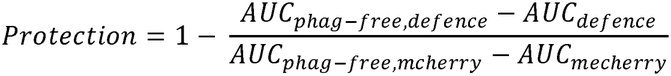

### Mathematical modelling

The bacteria-phage infection model was built as a generalized Lotka-Volterra model extended with lag phase^77^ and phage infection in MATLAB (vR2024b)), as described in Supplementary note 1. Bacterial growth parameters were optimised based on experimental data (Fig. S4). Phage life-history trait parameters were optimised based on bacterial infection growth curves, and further characterised through one-step growth curves to confirm their relative ranking among the three phages. Interactions between defences were incorporated at the community level only in the presence of the three-phage attack (Supplementary note 2). Simulated defence-phage interaction networks with 100 bacteria were generated from 2 to 6 phages, with the most generalist network and the most modular networks having the same overall connectance. Protection efficiency (E/e) was set at 1 first, with half-half of the defences being randomly assigned to be abortive or non-abortive infection systems. A set of defence-phage interaction networks were then generated by increasing random matrix-element swaps, following logarithmic scale, starting from each network to create a set of defence-phage networks with a gradient of modularity. Simulations were then run by partitioning the whole collection of bacterial hosts into different populations with equal amounts of members, six different times, and we tracked their population biomass over time under phage infections. Bacterial growth (AUC) was then normalised to the average AUC at the single defence population level to compare with the experimental data that were measured in other units. Sanity checks were performed by adding 1% Gaussian noise to parameter values describing bacterial growth, phage life-history traits, and defence efficiency (Supplementary note 3).

### Bioinformatics and Statistical analysis

*Pseudomonas aeruginosa* Refseq with defence systems annotated available on the Defensefinder^5^ website was used and plotted using R in Rstudio^78^. Pharokka^79^ was used to annotate phage genome. Proportion of each functional group of the annotated genome was then plotted using R in Rstudio^78^ and ggplot2^80^. Defensefinder^5^ was used to confirm the absence of anti-defence system in the three phages that targets the six defence systems (Table S4). The proteomic tree of all dsDNA *Pseudomonas aeruginosa* phages in the INPHARED database ^81^ (v. 14Apr2025) that existed in the VIPTree^82^ was built and plotted using VIPTree. Other figures were plotted using R in Rstudio^78^ and “ggplot2”^80^. The cosine similarity between pairs of defences was calculated and plotted using R package “igraph”^83^ and “ggraph”^84^.

Under phage cocktail treatment, BEF linear model and gDI model analysis was conducted on Box-Cox-transformed AUC values following established approaches^11,13,85^, with the transformation estimated using R package “MASS”^86^.

To compare the phage diversity, defence diversity effects and their interaction in the experimental data and simulated data, AUC values were scaled within each data source. To estimate the diversity-functioning decomposition terms across experiment and simulations, experimental data were used to estimate the data transform method as Box-Cox-transformed and then used across both experimental and simulated dataset.

## Acknowledgements

We thank everyone in the Multi-Defence consortium (https://sites.exeter.ac.uk/multidefence/) for valuable discussions throughout this study. We also thank Jeremy Dejardin for instructions and scripts in using Opentrons OT-2 liquid handling robot.

## Funding Statement

Biotechnology and Biological Sciences Research Council sLoLa BB/X003051/1 (awarded to M.A.B, J.P.J.H., S.v.H., and E.R.W.); Biotechnology and Biological Sciences Research Council BB/Y007743/1 (awarded to M.A.B, R.C.T.W., S.v.H., and E.R.W.)

## Declaration of interest

The University of Exeter has filled a patent application relating to the viPAO1 strain and its use. A.O., E.R.W. and S.v.H. are among the named inventors on the application. The authors declare no other competing interests.

## Data accessibility

Data and code used in this study will be deposited at https://github.com/TaoranFu/Benefit_of_pan_immunity available to reviewers and prior to acceptance.

## Contributions

Taoran Fu: Conceptualization, Methodology, Investigation, Formal analysis, Software, Visualization, Project administration, Writing - Original Draft, Writing - Review & Editing

Claudia Igler: Methodology, Writing - Review & Editing

Anna Olina: Investigation, Resources, Writing - Review & Editing Aleksei Agapov: Investigation, Resources, Writing - Review & Editing Christian D Harrison: Resources, Methodology

Matthew JN Thomas: Methodology, Writing - Review & Editing Rosanna CT Wright: Resources, Methodology

Multi-Defence Consortium

Stineke van Houte: Resources, Supervision, Funding acquisition, Writing - Review & Editing

Katharine Z Coyte: Conceptualization, Writing - Review & Editing

Edze R Westra: Conceptualization, Resources, Funding acquisition, Writing - Review & Editing

James PJ Hall: Conceptualization, Funding acquisition, Writing - Review & Editing,

Michael A Brockhurst: Conceptualization, Methodology, Supervision, Project administration, Funding acquisition, Writing - Original Draft, Writing - Review & Editing

