## Supplementary Material for "The benefits of bacterial pan-immunity depend on phage diversity and defence specificity"

Figure S1. Construction of defenceless *Pseudomonas aeruginosa*^1^, with plasmid-encoded singles defences. (A) Schematic showing PAO1 with deleted known defence systems (Gabija, RM type I and Helicase + DUF 2290). Single defence systems were introduced on (B) a medium copy number plasmid (pLOLA^2^, e.g. pLOLA-Shango), with a gentamycin marker. The DNA sequences of each defence systems and the strain of origins, cloning methods and primers see Supplementary Excel spreadsheet S1.

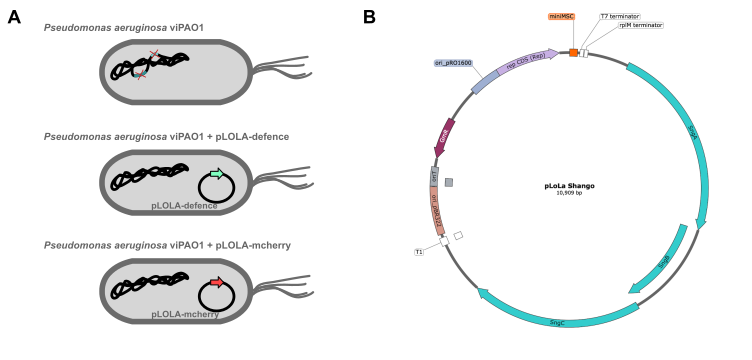

Figure S2. Defence interactions were weak against single phage challenge and not observed in the absence of phage.

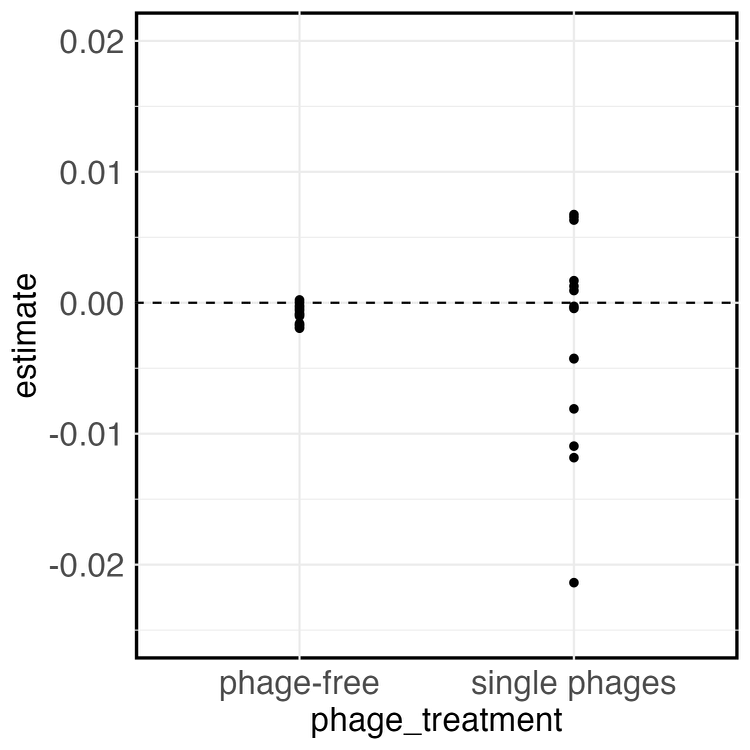

Figure S3. No significant correlation was observed between overlapping in phage specificity and interaction coefficient in phage-cocktail treatment.

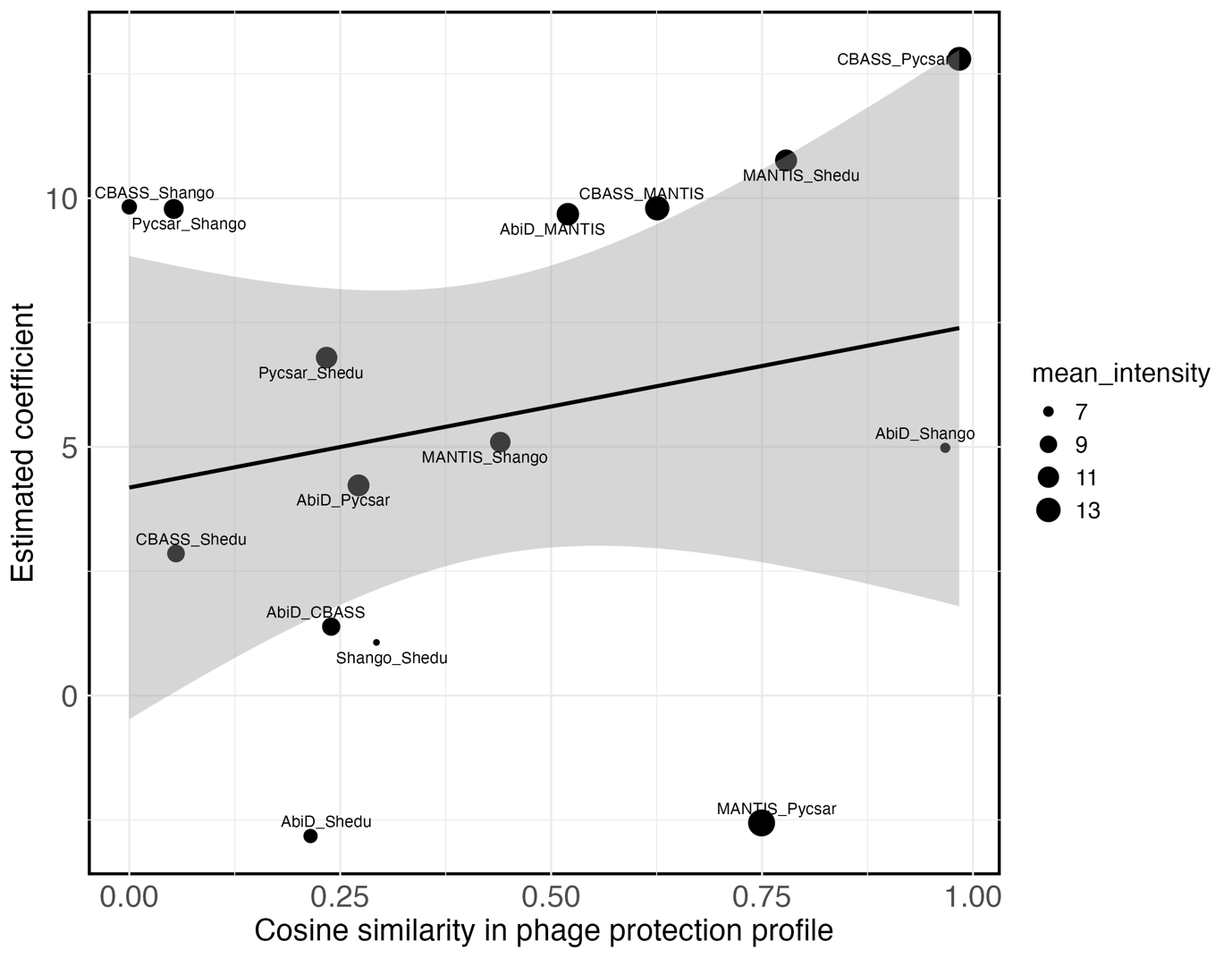

Figure S4. Experimental data versus parameters optimised simulations of (A) bacteria growth; (B) bacterial population growth quantified under single-phage attack (from left to right: PNM, PA5P2 and phiKZ); and (C) defence system (DS) efficiency value (*E/e*) against each phage.

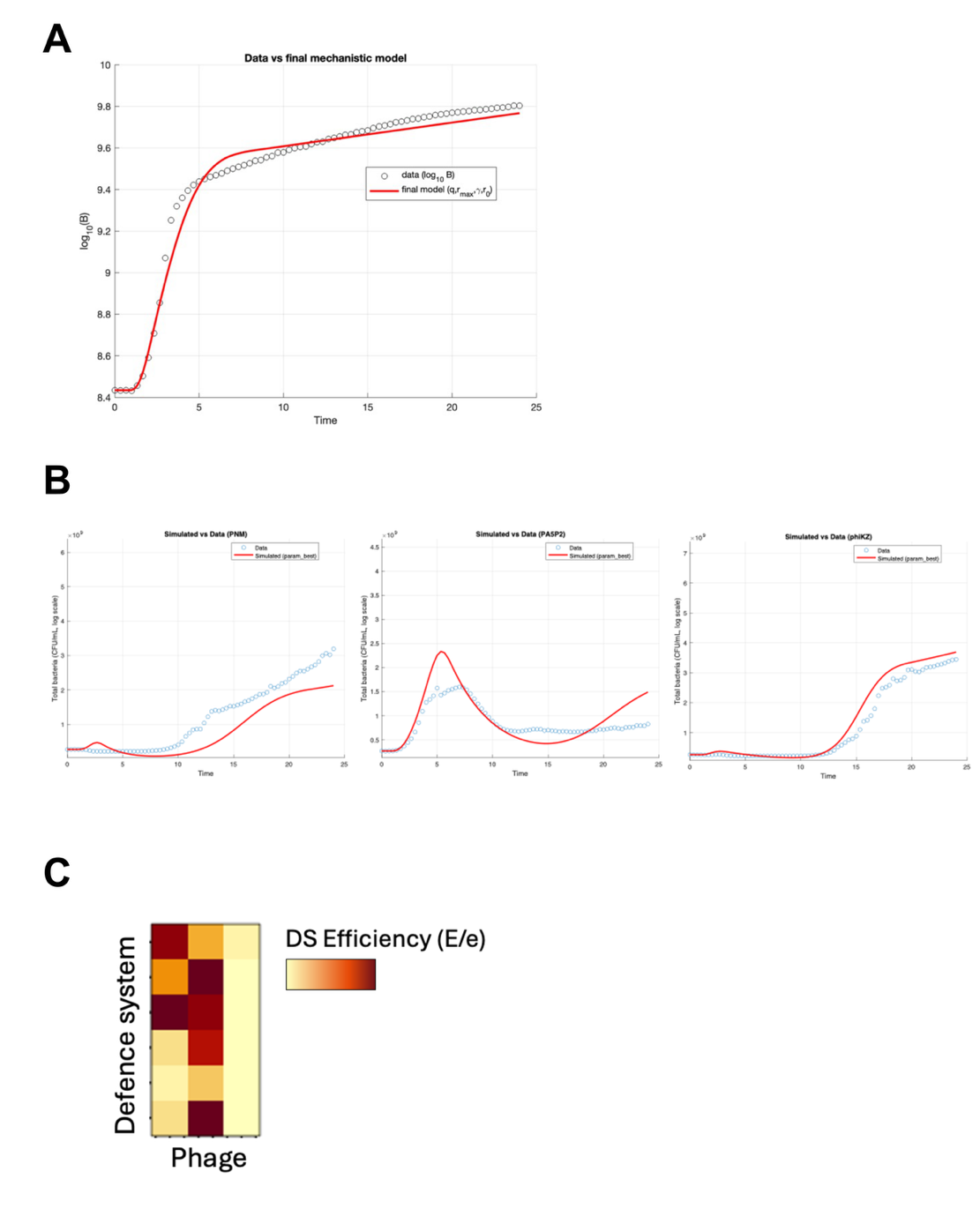

Figure S5. Benefits of defence diversity (in the simulations) were only observed against a diverse phage community.

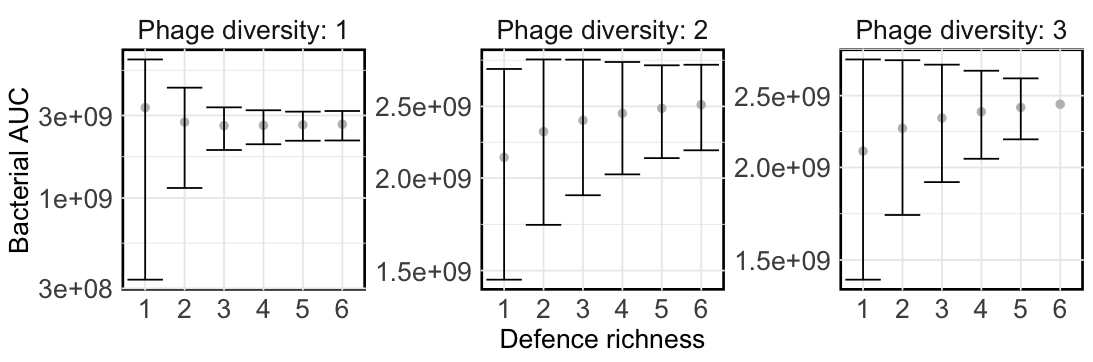

### Supplementary table

Table S1. A significant monotonic defence richness effect on bacterial population growth (linear and non-linear richness effect on the experimental setup under 3-phage community attack). Model estimates for linear and non-linear defence richness effects.

| Model | Term | Estimate | Std. Error | t value | Pr(>\|t\|) |
| --- | --- | --- | --- | --- | --- |
| Linear richness | (Intercept) | 13.3956 | 0.7963 | 16.822 | **< 2e-16** |
|  | diversity_level | 0.6335 | 0.2250 | 2.816 | **0.00579** |
| Non-linear richness | r.fac1 | -0.1538 | 0.5026 | 0.306 | 0.760 |
|  | r.fac2 | 0.2215 | 0.3179 | 0.697 | 0.487 |
|  | r.fac3 | -0.2801 | 0.3179 | -0.881 | 0.380 |
|  | r.fac4 | 1.8723 | 1.2310 | 1.521 | 0.131 |

Table S2. ANOVA of defence identity effects on residual variation after accounting for diversity level.

| **Term** | **df** | **Sum Sq** | **Mean Sq** | **F** | **p** |
| --- | --- | --- | --- | --- | --- |
| Pycsar | 1 | 106.83 | 106.833 | 29.117 | 4.25 × 10⁻⁷ |
| PAMS | 1 | 101.92 | 101.917 | 27.777 | 7.32 × 10⁻⁷ |
| Shedu | 1 | 157.12 | 157.121 | 42.823 | 2.24 × 10⁻⁹ |
| Shango | 1 | 163.57 | 163.570 | 44.580 | 1.19 × 10⁻⁹ |
| CBASS | 1 | 2.74 | 2.743 | 0.748 | 0.3892 |
| AbiD | 1 | 70.37 | 70.370 | 19.179 | 2.82 × 10⁻⁵ |
| Residuals | 105 | 385.26 | 3.669 | — | — |

Table S3. The strength of interactions varied among defence-defence pairs but were significantly positive for 6 defence pairings. Model comparison following the established method^3,4^ showed that full model with pair-specific interaction estimated was necessary.

| **Model** | **DI model** | **θ estimated** | **Residual df** | **Residual SS** | **Δdf** | **SS** | **F** | **p** |
| --- | --- | --- | --- | --- | --- | --- | --- | --- |
| DI Model 1 | STR | No | 108 | 1061.031 | — | — | — | — |
| DI Model 2 | ID | No | 103 | 458.476 | 5 | 602.555 | 33.983 | **<0.0001** |
| DI Model 3 | AV | Yes | 101 | 380.819 | 2 | 77.657 | 10.949 | **0.0001** |
| DI Model 4 | ADD | Yes | 96 | 376.782 | 5 | 4.037 | 0.228 | 0.9495 |
| DI Model 5 | FULL | Yes | 87 | 308.520 | 9 | 68.262 | 2.139 | **0.0344** |

Table S4. Summary of the phage strains.

| **phage** | **source** | **date first isolate** | **genus** | **known adsorption target** | **accession number** | **Anti-defence systems** | **reference** |
| --- | --- | --- | --- | --- | --- | --- | --- |
| PNM | Mtkvari River, Tbilisi, Georgia | 1999 | *PhiKMVvirus* | type IV pilus binding | OP292288.1 | - | ^5^ |
| PA5P2 | sewage water, Jyväskylä, Finland | 2015 | unknown | type IV pilus binding | unpublished | - | ^6^ |
| phiKZ (⏀KZ) | sewage water, Kazakhstan | 1975 | *PhiKMVvirus* | type IV pilus binding | NC_004629.1 | anti-Theoris | ^6^ |

### Supplementary notes

**Note 1. Mathematical Model**

For each non-Abi (non-Abortive type defence) strain *i*, at the abundance $B_{non-Abi}$, assuming a success defence rate *e* ∈ [0,1] against all *k* phages:

*Failed defence and lyse*

*Recover to grow*

$$\frac{{dB}_{non-Abi}}{dt}=g_{non-Abi}\times B_{non-Abi}-g_{non-Abi}\times B_{non-Abi}\times m_{non-Abi}-\sum_{j=1}^{k} {(\propto}_{j}\times B_{non-Abi}\times P_{j}+{e_{ij}\times L_{non-Abi,j}}/{{Tt}_{j}} ) (eq1)$$

$$\frac{{dL}_{non-Abi,j}}{dt}= \propto_{j}\times B_{non-Abi} \times P_{j}-{e_{ik}\times L_{non-Abi}}/{{Tt}_{j}}-{{(1-e_{ik})\times L}_{non-Abi}}/{{Tt}_{j}}$$

$$(eq2)$$

$$\frac{{dP}_{ij}}{dt}=b_{ij}\times\left( 1-e_{ij} \right)\times\left( {L_{non-Abi,j}}/{{Tt}_{j}} \right) (eq3)$$

Where $g_{non-Abi}$ is the bacterial growth rate that includes net growth rate and reduction in growth due to carrying-capacity or cell-cell competition, as shown in *eq8* and *eq9*; $m_{non-Abi}$ is the mutation rate at which non-Abi cells become resistant to phages; $\propto_{j}$ is the absorption rate of phage *j* with an abundance of $P_{j}$; $L_{non-Abi,j}$ is the abundance of infected non-Abi cells of the same strain *i* by phage *j* with a mean latent period of ${Tt}_{j}$; with either a successful defence at a rate, *e*, or propagates phage by burst size *b_ik_.* We assumed that all cells recovered from successful defence are still susceptible to the phages.

For Abi type defences, the equations are modified to include an efficiency of Abi success rate, *E* ∈ [0,1], affecting the burst of phages instead of defence rate from infection:

$$\frac{{dB}_{Abi}}{dt}= g_{Abi}\times B_{Abi}-g_{Abi} \times B_{Abi} \times m_{Abi}- \sum_{k=1}^{j} \propto_{j}\times B_{Abi} \times P_{j} (eq4)$$

$$\frac{{dL}_{Abi,j}}{dt}=\propto_{j}\times B_{Abi} \times P_{j}-{L_{Abi,j}}/{{Tt}_{j}} (eq5)$$

$$\frac{{dP}_{ij}}{dt}=\left( 1-E_{ij} \right)\times b_{ij}\times\left( {L_{Abi,j}}/{{Tt}_{j}} \right) (eq6)$$

These together give the dynamics of phage *j*:

$$\frac{{dP}_{j}}{dt}=\sum_{i=1}^{n} \frac{{dP}_{ij}}{dt}-\sum_{i=1}^{n} \propto_{ij}\times P_{j}\times B_{i} (eq7)$$

For all bacterial growth:

$${gg}_{i}=a_{i} \times r_{i}-\sum_{i=1 l=1}^{n} {A_{li}\times B}_{l} (eq8)$$

$$g_{i}={gg}_{i}+ {a_{i} \times r0}_{i} (eq9)$$

$$\frac{da}{dt}=kQ \times a\times\left( 1-a \right) (eq10)$$

Where ${gg}_{i} \geq0$ and $a$ (*a* ∈ [0,1]) represents a logistic form of lag phase; *a* represents a growth modulation factor that increases from near zero towards one as cells transition out of lag phase. The parameter *kQ* controls the rate of this transition, with higher values corresponding to a faster recovery of bacterial growth; $\sum_{li=1}^{n} {A_{li}B}_{i}$ is competition interaction strength from strain *l* to strain *i* with the total number of alive bacterial cells of strain *l*, *B_l_*, including ones in the latent period. The abundance of bacteria and phages are always larger than or equal to 0. Bacterial growth was observed even after the stationary phase likely due to the rich media and the metabolic versatility of the bacteria cells. Therefore, an additional growth term allowing growth beyond the carrying capacity was incorporated as ${r0}_{i}$, which was also initially suppressed during the lag phase see *eq9*. During ODE solving, bacterial and phage abundances below 10^-12^ were set to zero.

**Note 2. Interactions between defences were incorporated at the community level, as a function of the presence/absence of the 3-phage cocktail**

A term representing defence-defence interaction was added to *eq1* and *eq4* written as:

$${DD}_{i}=\sum_{l=1}^{n} {AA}_{il}\times B_{l}\times Y \times B_{i} (eq11)$$

$$\mathrm{where}Y=\prod_{k=1}^{3} \mathbb{I}\left( P_{k}>0 \right) (eq12)$$

in which ${AA}_{ji}$ is a symmetric defence-defence interaction coefficient describing how the abundance of defence *j* enhanced growth of defence *i* at the population level in the presence of the 3-phage cocktail, where a defence *i* incorporates protection against infection by the 3-phage attack through improved bacterial growth, counteracting phage-induced growth arrest (*eq1* and *eq2*). It was parameterised from the experimentally estimated pair-specific defence-defence interaction (Fig 2E), scaled by its maximum value to range [0,1], and then further scaled to 20% of the competition interaction $A$, giving it a final magnitude that was substantial (as suggested by coefficients of single defences *versus* defence-defence interactions, Fig 2D and 2E) but did not exceed competition interactions. Function *Y* depends on the present of all three phages, allowing the defence-defence interaction *DD_i_* specific to the three-phage cocktail.

**Note 3. Sanity checks performed by adding 1% Gaussian noise to parameter values describing bacterial growth, phage life-history traits, and defence efficiency.** Parameter values were then bounded to their biologically valid ranges determined by definitions, with non-negative values for growth and phage life-history parameters and values between 0 and 1 for defence efficiency. Bacterial growth parameters for sanity checks included *r*, *r_0_*, *A*, *C*, *m_Abi_*, *m_non-Abi_*, and *kQ*. Phage life-history traits included *α*, *β* and *Tt*. Defence system efficiency values were *E*/*e*.

**Note 4. Parameter optimisation using simulated annealing.** Simulated annealing is a stochastic optimisation method that allows broad exploration of global optima followed by local refinement through a gradual “temperature” cooling procedure^7^. Throughout the optimisation, new parameter sets were always accepted if better fitting, while allowing worse-fitting solutions based on the Boltzmann acceptance criterion with a temperature-dependent probability. Using simulate annealing for parameter optimisation allowed broader exploration of the parameter space at high temperatures followed by local refinement as the temperature decreased. Parameter optimisations were done following this order: first set was bacterial growth parameters *r*, *r_0_*, competition interaction magnitude *A* and lag phase recovery rate *kQ*; second phage life-history parameters *α*, *β* and bacterial resistant mutation rate *m*; then bacterial growth rate *r* for each defence strain; and finally efficiencies of each defence system *E* or *e* against each phage*.*

Matlab function ‘simulannealbnd’ was used for parameter optimisations, followed by local optimisation using ‘fmincon’ option. Eight workers (function ‘parfor’) were used to run optimisations in parallel, starting from initial parameter values, including one from the original parameter estimates and seven generated using Latin hypercube sampling (function ‘lhsdesign’) within the defined bounds, all described in Supplementary Excel spreadsheet S2. Simulated annealing was run with a maximum of 1000 iterations and 100,000 function evaluations, with initial temperature of 50, and an exponential cooling. The parameter set with lowest objective function was selected. Objective function is defined as the deviation from experimental data (log10-transformed), temporal slope differences (weighted by 0.05) and additional penalty for very significant deviation ( if <10% of the fifth percentile, from experimentally observed bacterial abundance). Trajectory of the above objective function was checked visually, showing that the objective function value dropped initially and then plateaued before the last 20% of simulated annealing iterations.

Initial values, upper and lower limits, and final values of each parameter see Supplementary Excel spreadsheet S2. Initial condition (total bacteria abundance, phage abundance, and $a$) was also described in Supplementary Excel spreadsheet S2.
